# Core and specialized root exudates define chemical niches for microbiome assembly across plant functional groups

**DOI:** 10.64898/2026.12.02.770803

**Authors:** Adrien Frémont, Edi M.-L. Wipf, Veronica Escalante, Nicolas Tsesmetzis, Lawrence Walker, Javier A. Ceja-Navarro, Kateryna Zhalnina

**Author notes:** Corresponding authors: Adrien Frémont,; Kateryna Zhalnina.

## Abstract

- Root exudates shape rhizosphere microbiomes and nutrient cycling, yet whether cover crop chemistry predicts microbiome assembly and function remains unresolved.
- We profiled sterile root exudates from eight cover crops representing legumes, brassicas, and grasses using untargeted LC-MS/MS. We then tested whether sterile exudates from four species, used as carbon source for liquid enrichment cultures, could select distinct microbial communities from a shared soil inoculum.
- The exudate chemical space was organized into a conserved core dominated by primary metabolites and specialized fractions enriched in isoflavonoids and saponins in legumes and coumarins in brassicas. Functional assignments revealed a core exudate metabolome enriched in compounds supporting microbial nutrition, whereas specialized fractions were enriched in symbiotic signals in legumes and defense and nutrient-mobilizing metabolites in brassicas. Distinct exudates selected species-specific bacterial communities, and nine shared taxa were enriched across the four single-species treatments. Broadly enriched genera included reported responders to core metabolites, whereas species-specific responders belonged to lineages with documented responses to specialized compounds.
- These findings support a model in which a resource-based core metabolome sustains shared microbial responses, while specialized chemistry contributes species-specific communities. This organization provides a testable chemical basis for linking cover crop diversity to rhizosphere functions and microbial assembly.

## Introduction

Plants allocate a substantial fraction of recently fixed carbon belowground through rhizodeposition, releasing chemically diverse mixtures of primary and specialized metabolites into the rhizosphere (O’Banion et al. 2023; McLaughlin et al. 2023; Fitzpatrick et al. 2020; Hu et al. 2018; Fitzpatrick et al. 2018; Lebeis et al. 2015). These compounds can shape microbiome assembly by providing growth substrates for microorganisms with compatible resource-use traits (Zhalnina et al. 2018), acting as chemoattractants or signaling molecules, and facilitating nutrient acquisition through processes such as metal chelation and microbially-mediated nutrient mobilization (Harbort et al. 2020). Specialized metabolites can impose additional selective filters through taxon-specific growth promotion or inhibition, as demonstrated for coumarins, triterpenes, camalexin, benzoxazinoids, and salicylic acid (Lebeis et al. 2015; Huang et al. 2019; Stringlis et al. 2018; Voges et al. 2019). Root-derived metabolites can also alter microbial colonization and biofilm formation, while their transformation by microorganisms generates additional substrates that shape cross-feeding interactions, competition, and community succession (Sasse et al. 2017; Korenblum et al. 2020).

By shaping which microorganisms become established and how active they are, root exudates can influence nutrient mineralization (Phillips et al. 2011), soil organic matter turnover (Finzi et al. 2015), and greenhouse gas production and consumption (Aulakh et al. 2001; Chen et al. 2019). These processes affect nutrient availability to plants (Dijkstra et al. 2013), soil carbon persistence (Sokol et al. 2019), and nitrogen retention (Subbarao et al. 2009). However, we still have a limited understanding of how variation in root exudate chemistry shapes microbial recruitment and, in turn, rhizosphere functions.

Root microbiomes share some taxa across plant species, while the presence and relative abundance of other taxa vary among hosts (Fitzpatrick et al. 2018; Schlaeppi et al. 2014). According to niche-based theory, the ability of microorganisms to establish and persist in a community depends on how their ecological traits match the local environment (Tilman 1982; Vellend 2010). Root exudates contribute to this environment by providing resources and chemical cues to which microorganisms respond differently. For example, developmental shifts in root exudation, combined with differences in bacterial substrate preferences, can drive rhizosphere microbial community succession (Zhalnina et al. 2018). Although root exudate composition varies among plant species, comparative metabolomics has identified a common set of metabolites exuded by *Arabidopsis thaliana*, *Brachypodium distachyon*, and *Medicago truncatula* (McLaughlin et al. 2023). These observations raise the possibility that metabolites consistently exuded across plant species favor bacteria with the shared ability to utilize or respond to them, whereas variation in exudate chemistry contributes to differences in microbial recruitment among hosts. This would predict that exudates shared across plant species enrich a common subset of soil bacteria, and that plants with more specialized exudates assemble more distinct bacterial communities.

Cover crops are particularly well suited to addressing this question because they represent diverse plant lineages that differ in their physiology, chemistry, and effects on agricultural soils (Blanco-Canqui et al. 2015). Legumes support symbiotic nitrogen fixation and can increase nitrogen availability; brassicas can mobilize nutrients and suppress weeds and soilborne pathogens through specialized metabolites; and grasses develop extensive root systems that contribute carbon to soil, reduce erosion and nitrate loss, and promote soil aggregation (Blanco-Canqui et al. 2015; Couëdel et al. 2019). Recent studies have shown that root exudate composition varies among cover crop species, cultivars, functional groups, and growth environments, and that differences in exudate chemistry can influence microbial functions (Heuermann et al. 2023; Seitz et al. 2023). Despite this variation, it remains unclear to what extent cover crops share a core set of metabolites and whether plant functional groups are characterized by specialized metabolites with distinct ecological functions. It is also unclear if differences in the composition of naturally exuded metabolite mixtures are sufficient to select distinct bacterial communities from the same soil.

Here, we characterized root exudates from eight widely used cover crops representing legumes, brassicas, and grasses. Using comparative metabolomics we defined a shared core metabolome and resolved functional-group-specialized chemical signatures. We used RhizoFunc, an evidence-guided atlas of rhizosphere metabolite functions, to assign literature-supported rhizosphere functions to identified exudates. Using soil enrichments supplied with sterile exudates from four representative cover crop species, we tested whether differences in exudate composition alone could yield distinct microbial communities from a common soil inoculum while consistently enriching a shared subset of taxa. Together, our findings support a model in which shared exudate metabolites provide common resources and cues for microbial recruitment, while variation in specialized metabolites may help explain why different plant species favor different taxa.

## Materials and methods

### Plant growth and root exudate collection

Eight plant species spanning three functional groups were selected to represent cover crops used across the United States: two legumes, pea (*Pisum sativum* L.) and crimson clover (*Trifolium incarnatum* L.); two brassicas, canola (*Brassica napus* L.) and white mustard (*Sinapis alba* L.); and four grasses, comprising the C3 species wheat (*Triticum aestivum* L.) and cereal rye (*Secale cereale* L.) and the C4 species sorghum-sudangrass (*Sorghum bicolor* (L.) Moench × *S. bicolor* var. *sudanense*) and foxtail millet (*Setaria italica* (L.) P. Beauv.). Seeds were surface-sterilized using species-specific ethanol and sodium hypochlorite treatments adapted from published protocols (Bordallo et al. 2002; Mouradov et al. 2006; Niu et al. 2018) and germinated on 0.8% (w/v) agar containing 1/10-strength Murashige and Skoog (MS) medium (pH 5.5) (Methods S1).

Plants were grown gnotobiotically in hydroponic Microbox culture vessels (SACO2, Belgium) containing sterilized glass beads as an inert substrate, with four to five replicate vessels per species and two seedlings per vessel. Each vessel received 325 mL of sterile 1/10-strength MS medium (pH 5.5), which was replaced with 1/5-strength MS medium five days after seedling transfer and replenished after each exudate collection (Methods S2).

Exudates were collected during active plant vegetative growth on days 15 and 25 for metabolomics and on day 35 for microbial enrichments. At each collection, 300 mL of exudate-containing medium was filtered through a 0.2-µm membrane. Of the filtrate, 10 mL was stored at −20 °C for total organic carbon and nitrogen analysis using a Shimadzu TOC-L Analyzer (data reported in Table S1), while 280 mL was frozen at −80 °C and lyophilized for untargeted liquid chromatography-tandem mass spectrometry (LC-MS/MS). Plant-free vessels were processed identically and served as metabolomics blanks to account for contamination from the medium, substrate, and collection procedure.

### Root exudate extraction and LC-MS/MS analysis

Lyophilized exudates were extracted in LC-MS-grade methanol using sequential salt-precipitation and centrifugation steps and divided into aliquots for reversed-phase positive-mode (RP-pos) and hydrophilic-interaction chromatography negative-mode (HILIC-neg) analyses; extraction blanks were processed in parallel (Methods S3). Extracts were analyzed on a Vanquish UHPLC system coupled by heated electrospray ionization to an Orbitrap Exploris 480 mass spectrometer (Thermo Fisher Scientific), using an ACQUITY Premier HSS T3 column (RP-pos) or an ACQUITY UPLC BEH Amide column (HILIC-neg; both Waters Corporation). Full-scan spectra (m/z 65-975) were acquired at a resolving power of 120,000, and data-dependent MS/MS spectra at 30,000 with stepped normalized collision energies of 20%, 40%, and 80%. Pooled quality-control (QC) samples were injected at fixed intervals along the randomized sample sequence. Chromatographic gradients and source parameters are provided in Methods S4.

### Untargeted metabolomics data processing and annotation

Raw files were converted to mzML with msConvert (Chambers et al. 2012) and processed separately per ionization mode in MZmine 3.9.0 (Schmid et al. 2023). Each sequence comprised 83 experimental samples, procedural and extraction blanks, eight pooled QC samples distributed throughout the run, and pooled samples acquired by data-dependent MS/MS. Chromatograms were constructed with the ADAP algorithm, deconvolved, aligned across samples (5 ppm mass tolerance), and subjected to ion-identity networking (Schmid et al. 2021) to flag redundant adducts and in-source fragments; peak-area tables and consensus MS/MS spectra were exported for statistical analysis, SIRIUS, and Global Natural Product Social Molecular Networking (GNPS) Feature-Based Molecular Networking (FBMN).

Feature filtering was performed per ionization mode in R v4.5.0. Features were retained when detected in at least three biological replicates of one species-by-time-point condition and when associated, directly or through an ion-identity group, with an MS/MS spectrum. Contaminants were identified by comparing each condition with each blank type (solvent extraction blanks and no-plant exudate-collection controls) separately. A feature detected in more than one blank was retained as plant-derived signal only if, in at least two conditions, it exceeded every blank type by more than 3-fold (limma TREAT test) with Benjamini-Hochberg-adjusted p < 0.05; features detected in at most one blank were retained automatically. Data quality was assessed from the pooled QC samples using total-signal stability, per-feature coefficients of variation, detection and missing-value rates, retention-time drift, and principal-component analysis (Fig. S1). Full processing parameters are given in Methods S5.

Features were annotated using an integrated workflow (Sas et al. 2025) combining GNPS FBMN and spectral-library searches (Nothias et al. 2020), SIRIUS v6.1.0 and CSI:FingerID for molecular-formula and structure prediction (Dührkop et al. 2015, 2019), CANOPUS for chemical-class assignment (Dührkop et al. 2020), mzCloud, and an in-house library of 1,263 authentic standards. Annotations were harmonized against PubChem, ranked by evidence, manually curated, and collapsed to compound-level entries after removing redundant adducts, isotopologues, and duplicate assignments. Detailed thresholds and curation rules are provided in Methods S6. Confidence was assigned according to four levels (Sumner et al. 2007): level 1, authentic-standard confirmation by MS/MS and retention time; level 2, probable structure supported by at least two independent MS/MS approaches or a partial standard match; level 3, tentative structure supported by one spectral-library or in silico MS/MS match; and level 4, molecular-formula or compound-class assignment. Identifications below level 1 are putative. Compound-level analyses of core and specialized metabolites used high-confidence annotations: levels 1 and 2, plus level-3 annotations based on an exact match to an experimental reference spectrum in the GNPS library. Complete annotations and supporting evidence are provided in Table S2.

### Metabolomics statistical analyses

Analyses were performed separately for RP-pos and HILIC-neg data in R v4.5.0 on log_2_-transformed, gap-filled feature intensities (Methods S7). Differential abundance was tested with limma v3.64.3 (Ritchie et al. 2015) using moderated t-tests or, for multi-group comparisons, a moderated F-test followed by all pairwise contrasts, with Benjamini-Hochberg correction (adjusted p <0.05); significant features were additionally required to exceed a 3-fold change (FC) using TREAT (McCarthy and Smyth 2009). Features were labeled group-specific when the highest-abundance group cleared the TREAT threshold against every other group or when the feature was reproducibly detected in that group (60% prevalence) but absent from all others. Features were labeled core when equivalence within a 3-fold margin was established for every pairwise contrast (two one-sided tests, α = 0.10) (Schuirmann 1987) and the feature was detected in at least 90% of samples of every group.

Structure-aware chemodiversity was computed from pairwise DreaMS spectral-embedding dissimilarities (one minus cosine similarity) (Bushuiev et al. 2025). Structure-weighted beta diversity was quantified with generalized UniFrac distances (α = 0.4) integrating metabolite abundance and DreaMS dissimilarity. Treatment effects were tested by PERMANOVA (9,999 permutations) and visualized by non-metric multidimensional scaling. The chemical landscape of all QC-passing features was visualized by UMAP on the DreaMS distance matrix (visualization details in Methods S7).

### Functional classification of metabolites

Putative rhizosphere functions were assigned using RhizoFunc v1.0-beta (https://rhizofunc.org) (Frémont and Zhalnina 2026), which classifies compounds against a curated two-level taxonomy of seven functional domains and 36 functional families (Table S3). Candidate compounds comprised the 773 unique annotated metabolites assigned to core or functional-group-specific categories. For each compound, literature evidence was retrieved from PubMed, CrossRef, Scopus and a curated full-text corpus, condensed into evidence statements, and classified by a large language model into a primary and optional secondary functional family, with a justification and a confidence rating constrained by evidence-based rules (Methods S8). In an audit of 30 randomly selected high- or medium-confidence assignments, expert review of the cited evidence agreed with 22 (73%), including all 10 high-confidence assignments. All functional assignments, confidence ratings, justifications and supporting references are reported in Table S4 and can be browsed in the RhizoFunc atlas.

### Exudate enrichment of soil microbial communities

Filter-sterilized root exudates collected during active vegetative plant growth (day 35) from pea (legume), mustard (brassica), wheat (C3 grass), and sorghum (C4 grass) were used for microbial enrichment experiments. Exudates were tested individually or as an equal-ratio mixture. Because exudates were collected in nutrient medium, each treatment supplied both medium-derived and plant-derived carbon; total organic carbon of the four exudate solutions was comparable to that of the plant-free control medium, and total nitrogen was dominated by the medium in all treatments (Table S1). Treatments therefore differed chiefly in the composition of plant-derived compounds rather than in the quantity of carbon supplied. The microbial inoculum was prepared by homogenizing 10 g of freshly collected agricultural soil (Davis, CA; 38°32′32.6″N, 121°47′29.5″W), sieved through a 2-mm mesh, in 200 mL of 1/10-strength MS medium. Each treatment consisted of four replicate cultures containing 4.0 mL of sterile exudate and 0.8 mL of soil slurry. Cultures were incubated at 27 °C in the dark for 5-7 days, followed by two successive transfers of 0.8 mL of culture into 4.0 mL of fresh, treatment-matched exudate, yielding three generations (G1-G3) over three weeks. Baseline samples (T0; n=4) containing the four-species exudate mixture with soil slurry were collected immediately after inoculation. No-exudate controls contained exudate-free medium collected from identically maintained unplanted vessels and live soil slurry, whereas no-inoculum controls contained the exudate mixture and 0.2-µm-filtered soil slurry. Both followed the same passage schedule (Methods S9). G3 cultures (T1), T0 inoculum, and controls were collected for microbial community profiling via 16S rRNA gene amplicon sequencing.

### 16S rRNA gene amplicon sequencing and sequence processing

DNA was extracted from pelleted cultures using the PowerSoil Pro Kit (Qiagen). The dataset comprised 28 samples in seven groups (T0 inoculum, no-exudate control, four single-species treatments, and the four-species mixture; n = 4 each). No-inoculum controls yielded no reads, confirming sterility, and were excluded. The V4 region of the prokaryotic 16S rRNA gene was amplified with primers 515F and 806R, and libraries were prepared and sequenced (paired-end) by Novogene on an Illumina NovaSeq 6000 (Methods S10).

Reads were processed in QIIME 2 amplicon-2025.4 (Bolyen et al. 2019), and amplicon sequence variants (ASVs) were inferred with DADA2 (Callahan et al. 2016) with consensus chimera removal (Methods S10). Taxonomy was assigned with the QIIME 2 naive Bayes classifier (Bokulich et al. 2018) trained on SILVA 138 clustered at 99% identity (Quast et al. 2013); ASVs classified as Eukaryota, mitochondria, or chloroplasts, or unassigned at the domain level, were removed. Data were integrated as phyloseq objects (McMurdie and Holmes 2013) in R v4.5.0, and occurrence filtering retained ASVs detected in at least two replicates of at least one treatment. Samples were rarefied to 87,828 reads for alpha-diversity analyses only, excluding two low-depth pea samples; non-rarefied counts were retained for differential-abundance and beta-diversity analyses. Medium-responsive contaminant ASVs were identified using the no-exudate control with DESeq2-based enrichment and prevalence criteria (Methods S11), removing 81 ASVs and leaving 2,390 ASVs for downstream analyses.

### Microbial community statistical analyses

Analyses were conducted in R v4.5.0 with Benjamini-Hochberg correction (adjusted p < 0.05) unless otherwise stated. Shannon diversity was calculated from the rarefied, contaminant-filtered table; multi-group differences were evaluated by one-way ANOVA with Tukey’s HSD test and two-group comparisons by Welch’s t-test. Beta diversity was evaluated on non-rarefied, contaminant-filtered data using Bray-Curtis dissimilarity. Treatment effects were tested by PERMANOVA (adonis2, vegan v2.7.3; 9,999 permutations), with post-hoc pairwise species comparisons by pairwise.adonis (pairwiseAdonis v0.4.1) on Bray-Curtis distances (Oksanen et al. 2019; Arbizu [2017] 2017). Homogeneity of multivariate dispersion was assessed with betadisper permutation tests, and communities were visualized by principal coordinates analysis.

For occurrence analyses (Euler and Upset diagrams), an ASV was considered present in a treatment when detected in at least two replicates. Differential abundance was evaluated with DESeq2 (Love et al. 2014) on occurrence-filtered, non-rarefied counts using median-of-ratios normalization and Wald tests. ASVs with adjusted p < 0.05 and |log_2_ FC| > 2 in an exudate treatment compared with T0 were classified as enriched or depleted. ASVs absent from all replicates of one group were retained as enriched or depleted ASVs only if detected in at least two of the four replicates of the group in which they were more abundant.

### Data availability

The LC–MS/MS metabolomics data have been deposited in MassIVE under accession MSV000101455. Microbial 16S rRNA gene amplicon sequencing data have been deposited in the NCBI Sequence Read Archive (SRA) under BioProject accession PRJNA1568151. All other data supporting the findings of this study are available within the article and its Supporting Information.

## Results

### Root exudate chemodiversity is structured by plant species and functional group

To determine how plant species and functional group structure root exudate chemistry, we profiled sterile exudates from eight species spanning three functional groups: legumes (clover and pea), brassicas (canola and mustard), and grasses, both C₃ (wheat, rye) and C₄ (sorghum, millet). Exudates were collected after 15 and 25 days of growth and analyzed using untargeted LC-MS/MS (Fig. 1). Following quality control, removal of contaminants and features detected only at the MS1 level, we retained 2,294 distinct features in RP-pos and 482 in HILIC-neg (Fig. S1). Of these, 2,234 received compound-level annotations, 436 were resolved only to the pathway, superclass, or class level, and 106 remained unannotated. Confidence scoring assigned 150 annotations to level 1 and 199 to level 2 (Table S2, Fig S1D).

**Fig. 1.**
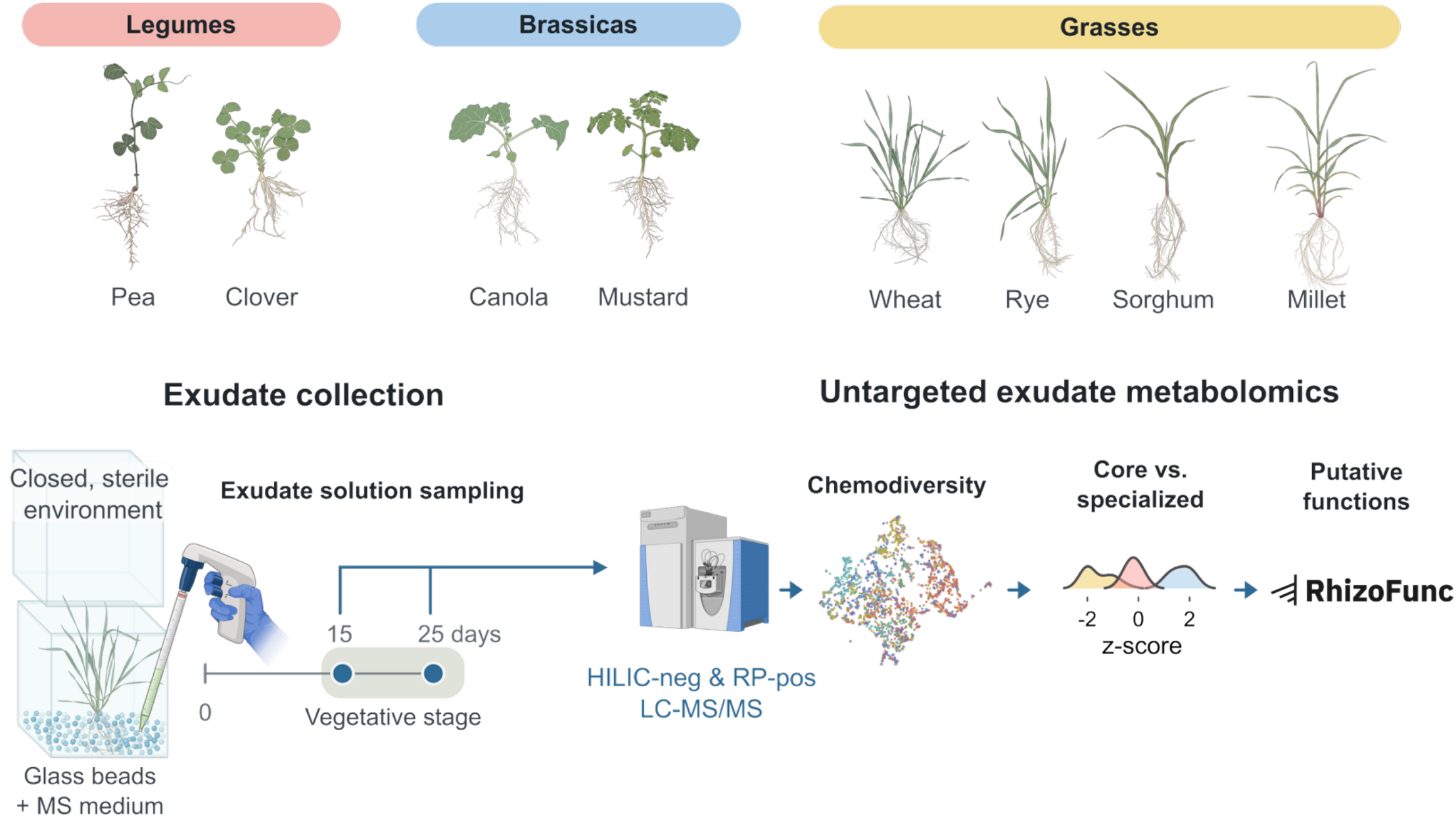
Experimental design for the analysis of cover crop root exudate diversity and composition across species. Eight cover crop species from three functional groups. Plants were grown gnotobiotically in hydroponic vessels filled with sterile glass beads and MS medium. Root exudates were collected on days 15 and 25 for metabolomics analyses. Exudates of all species were analyzed by untargeted liquid chromatography-tandem mass spectrometry (LC-MS/MS) in reversed-phase positive (RP-pos) and hydrophilic interaction negative (HILIC-neg) modes and assessed for chemodiversity, core or functional-group-specialization, and assigned to putative rhizosphere functions using the RhizoFunc atlas.

Ordination of structure-informed beta diversity revealed distinct exudate metabolomes across plant functional groups, with species clustering within their respective groups (p < 0.001; Fig. 2). These patterns suggest that species identity and plant functional group are major determinants of root exudate chemistry (Table S5). Shannon diversity varied significantly among species at both sampling points (one-way ANOVA, p < 0.001; Fig. S2A). In RP-pos, legumes and brassicas had a higher chemical diversity than all four grass species, with millet showing the lowest diversity. In HILIC-neg mode, mustard exhibited the highest diversity, while millet again showed the lowest.

**Fig. 2.**
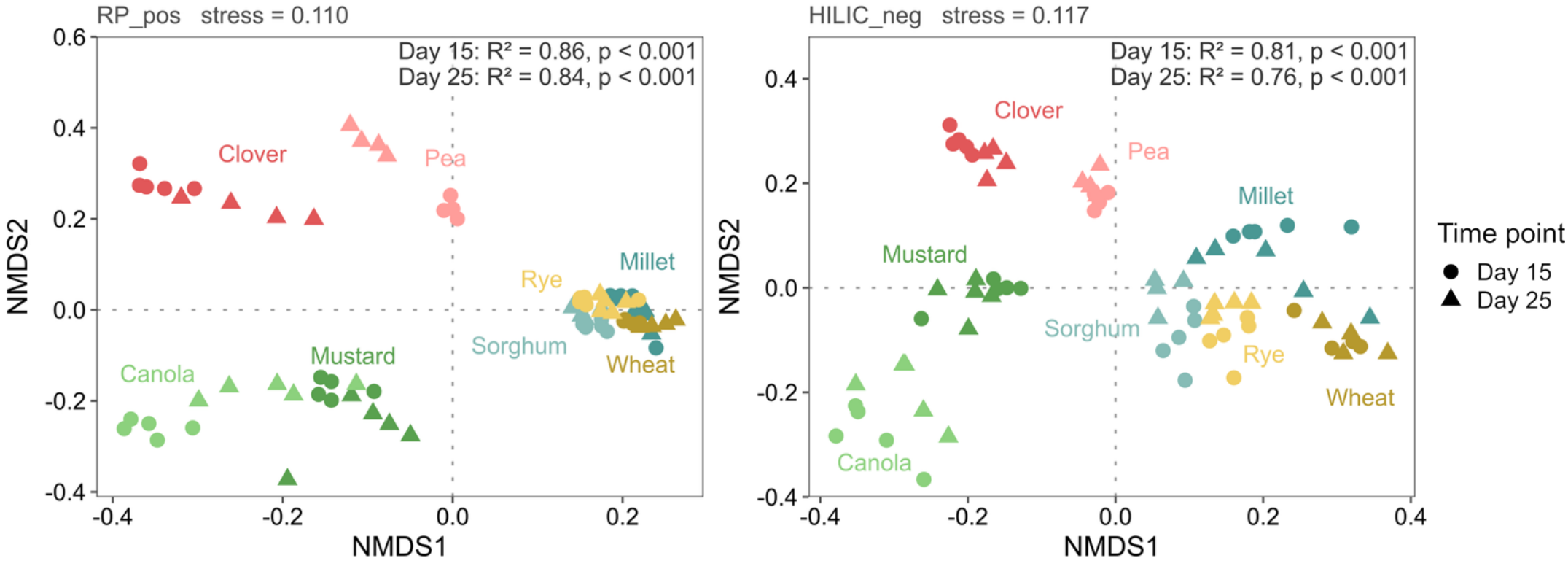
Cover crop root exudate profiles. Non-metric multidimensional scaling (NMDS) of exudate profiles from both days, RP-pos and HILIC-neg, based on generalized UniFrac dissimilarities weighted by MS/MS spectral similarity (DreaMS embeddings); R^2^ and p from PERMANOVA on species (9,999 permutations), run separately for each day.

To examine how plant functional groups shape exudate metabolome composition, MS/MS spectra were transformed into spectral embeddings using DreaMS and projected with UMAP (Fig. 3). The resulting chemical space organized exudates into distinct pathway-enriched regions, indicating that the learned embeddings captured biosynthetic relationships (Fig. 3A,B). Differential abundance analysis (moderated F-test, pairwise contrasts, adjusted p < 0.05) was used to classify exudates as functional group-specific (FC > 3 against all other groups, TREAT) or core (statistically equivalent and FC < 3 across all groups, two one-sided tests). These classifications delineated distinct regions of legume-, brassica-, and grass-specific, as well as a group of shared core exudates in the chemical space (Fig. 3C). Legume- and brassica-specific exudates predominated among shikimates and phenylpropanoids (93%), polyketides (82%), terpenoids (71%) and alkaloids (69%). In contrast, grass specialization was limited with its largest shares in fatty acids and carbohydrates (respectively 22% and 17%). Core exudates predominated among amino acids and peptides (52%), fatty acids (41%) and carbohydrates (50%) (Fig. 3D).

**Fig. 3.**
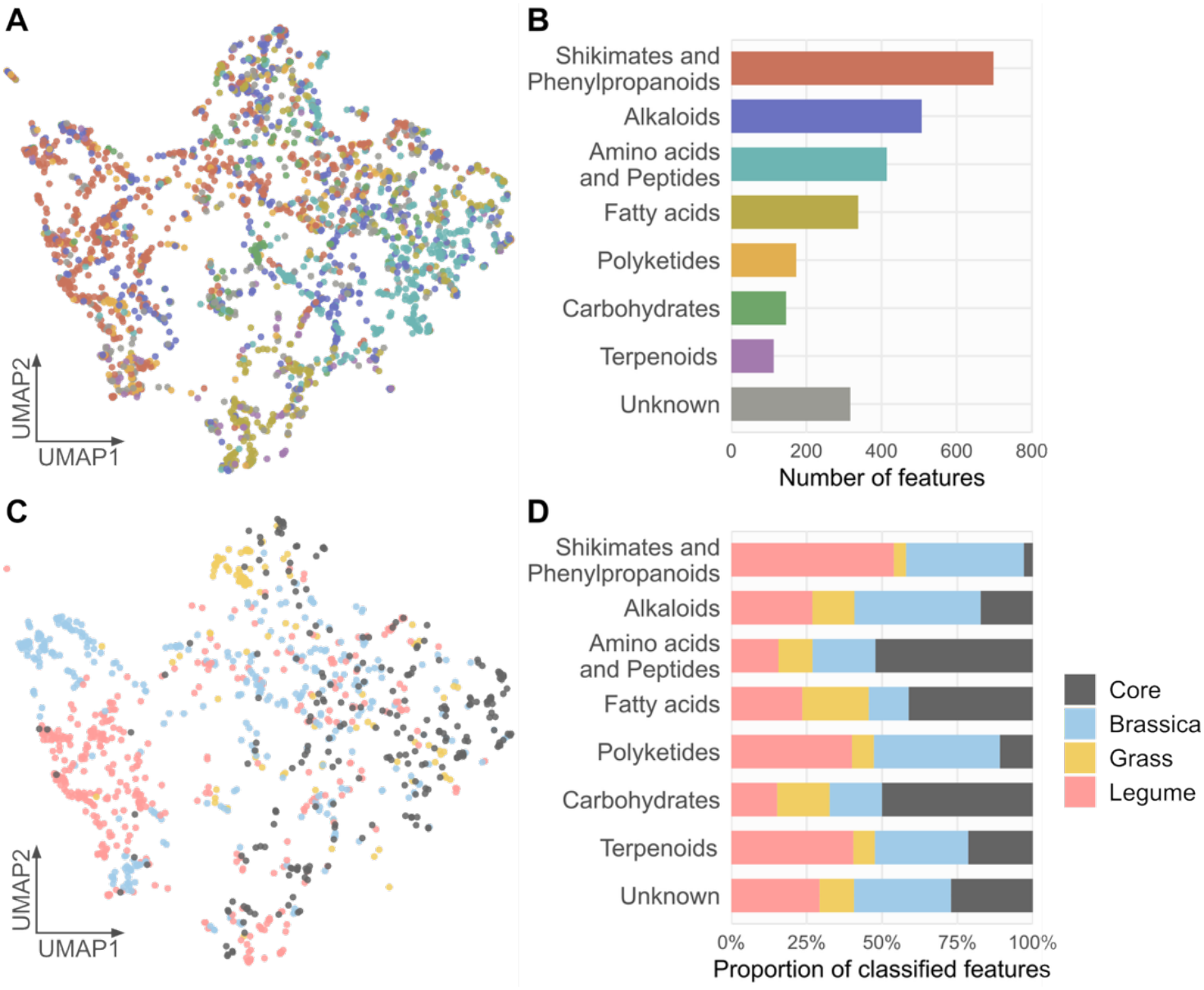
Chemical landscape of root exudates. Features from both sampling times (days 15 and 25) and both ionization modes (RP-pos, HILIC-neg) are shown. (**A**) UMAP embedding of DreaMS MS/MS spectral embeddings (cosine metric), computed jointly for both ionization modes; each point is a metabolite feature, colored by biosynthetic pathway. (**B**) Number of features per pathway, both modes pooled. (**C**) The same UMAP, with features colored by differential-abundance class across plant functional groups. Classes were assigned separately for each ionization mode and sampling time, and colors show the class a feature received at either time point. Features were classed as specialized to one group if they were significantly more abundant in that group than in every other group (fold change significantly > 3; limma TREAT, adjusted p < 0.05). They were classed as core if their abundance was equivalent across all groups (within a 3-fold margin; two one-sided tests [TOST], α = 0.10) and they were detected in > 90% of samples in every group. (**D**) Classes by pathway, both modes pooled; a compound detected in both modes is counted once per mode.

Among the metabolites identified with high confidence, 37 were classified as core, 32 as brassica-specialized, 47 as legume-specialized and 7 as grass-specialized (Fig. 4; Table S6). Core metabolites were dominated by amino acids and peptides (41%) and alkaloids (22%), and included the proteinogenic amino acids alanine, phenylalanine, proline, serine, tyrosine and valine, and the nitrogen-rich metabolites allantoin and allantoic acid. Brassica-specialized metabolites were dominated by shikimates and phenylpropanoids (41%) and alkaloids (31%), and included the coumarins scopoletin, esculetin, fraxetin, fraxidin, isofraxidin and bergaptol, three indole-3-carboxaldehyde derivatives, and goitrin, a glucosinolate breakdown product. Legume-specialized metabolites were dominated by shikimates and phenylpropanoids (70%), and included the isoflavones formononetin, daidzein, biochanin A, calycosin, afromosin, odoratin and pseudobaptigenin, the pterocarpan medicarpin, and the soyasaponins I and Be. The seven grass-specialized metabolites were chemically heterogeneous, comprising the phenylalanine derivatives Leu-Phe, γ-Glu-Phe and N-acetyl-L-phenylalanine, sucrose, citraconic acid, and the phenolic glycosides caffeyl alcohol glucoside and benzoylglycerol glucuronide, none of which was grass-specialized at both sampling days. Together, these analyses resolved a core exudate metabolome dominated by primary metabolites and group-specific metabolomes enriched in specialized metabolites. We next assessed whether these metabolomes also differ in their potential rhizosphere functions.

**Fig. 4.**
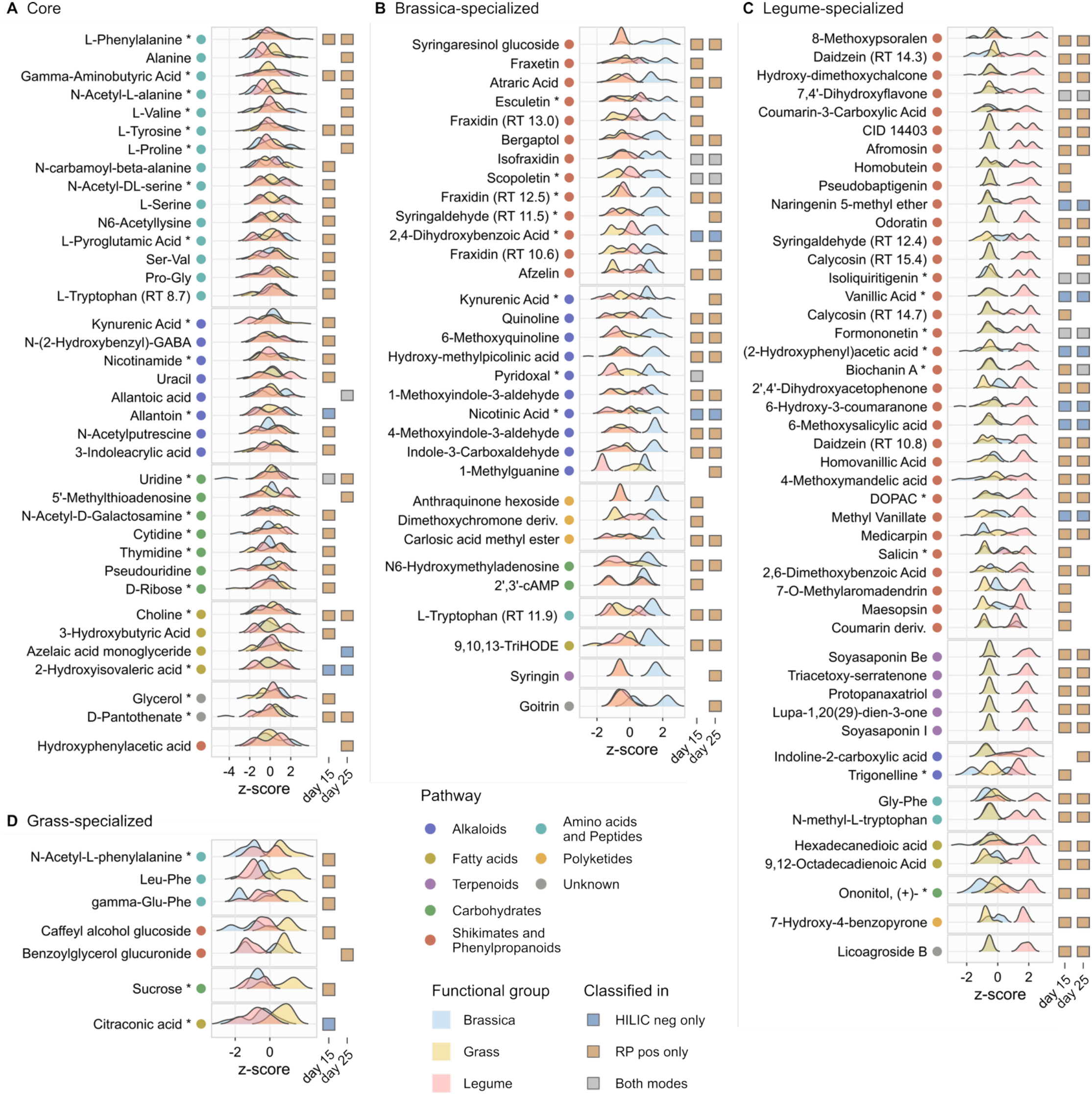
Compounds with high-confidence annotations classified as core (**A**), brassica-specialized (**B**), legume-specialized (**C**), or grass-specialized (**D**) at each sampling time. Ridgelines show distributions of log-transformed, z-scored intensities per plant functional group (fill), with z-scores computed across samples from the time point(s) at which each compound was classified. Where several features matched the same compound, or a compound was detected in both ionization modes, z-scores were averaged per sample. Filled squares mark the time point(s) of classification, colored by the supporting ionization mode(s). Compound names given as IUPAC names were replaced with a common synonym or simplified by removing unresolved stereodescriptors; retention times (RT, min) distinguish compounds that share a name but elute at different times (putative isomers). Asterisks indicate level 1 annotations; all others are level 2 or GNPS spectral matches. Full annotations with original names are provided in Table S6

### Core and specialized exudates differ in rhizosphere functional potential

To systematically characterize the functional potential of core and specialized exudates, we classified them with RhizoFunc (Frémont and Zhalnina 2026). Of the 773 annotated metabolites classified as core or specialized, 209 were linked to at least one literature-supported rhizosphere function (Table S4), of which 84 had high- or medium-confidence support and were retained for downstream analysis (Fig. 5; Table S4). Core metabolites showed the greatest functional breadth, spanning 13 functional families, led by growth substrate-driven community selection (35% of assignments), followed by allelopathy (13%) and chemotaxis-based microbial attraction (10%). The legume-specialized fraction spanned eight families and was dominated by symbiotic recognition and recruitment (32%), followed by direct pathogen inhibition and allelopathy (21% each). Brassica-specialized metabolites spanned nine families, led jointly by direct pathogen inhibition and micronutrient mobilization (17% each), followed by allelopathy and chemotaxis-based microbial attraction (13% each). Grass-specialized metabolites received only seven functional assignments, three of them under growth substrate-driven community selection. Together, these results suggest that the core exudate metabolome is enriched in metabolites with substrate-related functions that may support fundamental microbial processes, alongside specialized exudate profiles that are enriched in compounds associated with symbiotic signaling in legumes and defense and nutrient acquisition in brassicas.

**Fig. 5.**
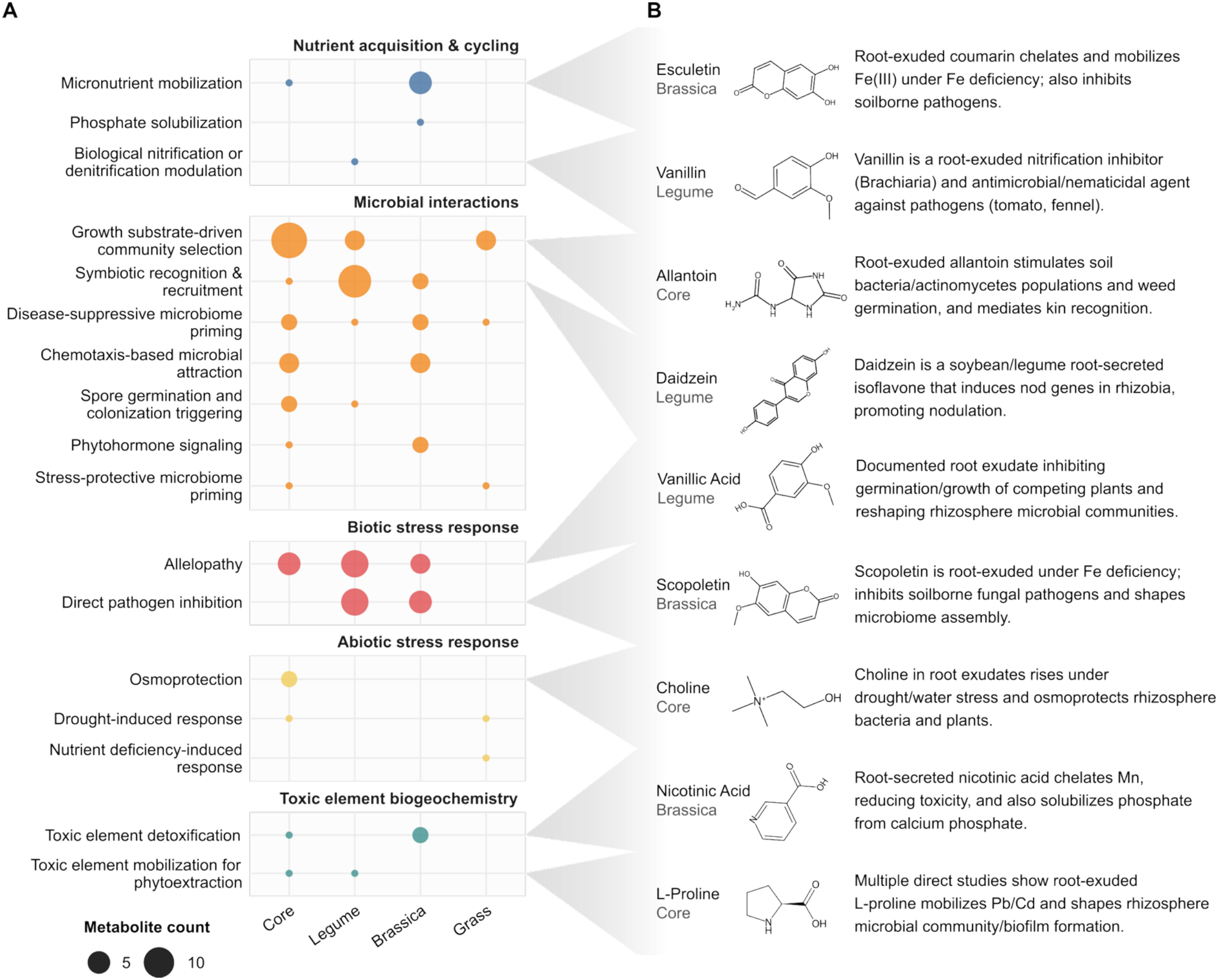
Putative rhizosphere functions of exudate compounds, assigned with RhizoFunc. (**A**) Number of annotated compounds (bubble size) assigned to each literature-supported rhizosphere function (rows), shown by exudate class (core or group-specialized; columns). Functions are grouped into five functional domains (color). Only high- and medium-confidence primary functional assignments are shown. (**B**) Best-supported example compound(s) for each functional domain, showing the compound name, exudate class, structure, and a brief summary of supporting evidence. Grey arrows link each example compound to the function it was assigned to. Full functional assignments are provided in Table S4

### Sterile root exudates drive shared and species-specific microbial community assembly

Having established that exudate chemistry and functional potential differed among plant groups, we next tested whether contrasting exudate mixtures could select distinct microbial communities from a shared soil inoculum. Serial enrichment cultures received sterile exudates from each functional group (pea, mustard, wheat, and sorghum), either individually or combined in a mixture, as the carbon source.

Exudate-enriched communities differed significantly from the initial soil inoculum and exhibited reduced alpha diversity (PERMANOVA on Bray-Curtis distances, p < 0.001; Welch’s t-test, p < 0.001; Fig. S3). Community composition also differed significantly among the five exudate treatments (PERMANOVA on Bray-Curtis distances, p < 0.001; Fig. 6A), and all pairwise comparisons were significant (adjusted p < 0.05). Dispersion was homogeneous for all pairs except mustard versus pea (PERMDISP, adjusted p < 0.05, Table S7), indicating that treatment separation reflected compositional differences. Shannon diversity also differed across treatments (ANOVA, p < 0.05; Fig. 6B); pea communities were significantly less diverse than mustard, sorghum and mix, while wheat communities did not differ from any other treatment (Tukey HSD, p < 0.05).

**Fig. 6.**
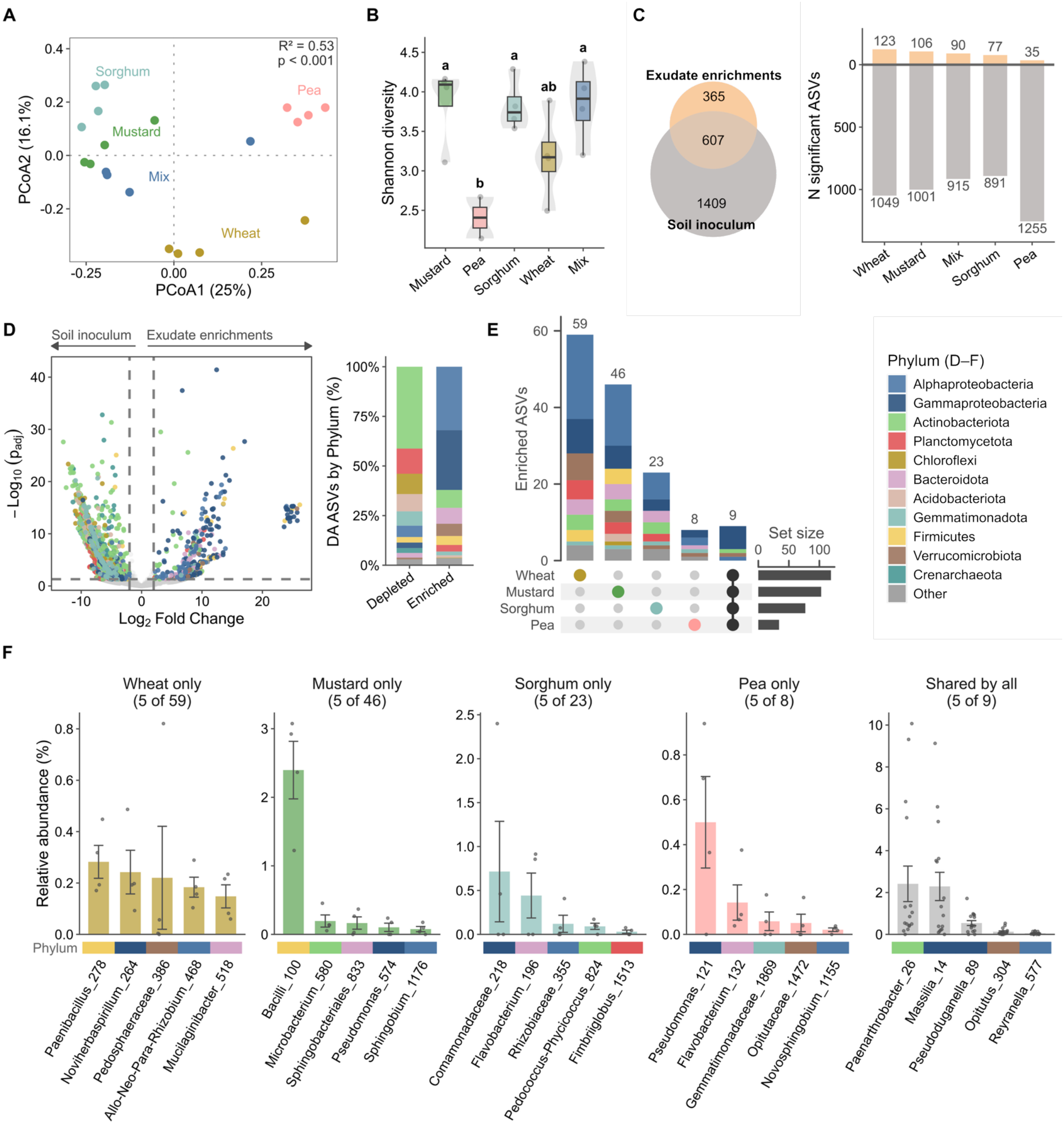
Root exudates select distinct microbial communities from a common soil inoculum. (**A)** PCoA of Bray-Curtis dissimilarities among microbial enrichment communities (n = 4); R^2^ and p from PERMANOVA. (**B)** Shannon diversity of the same communities (rarefied data; two low-depth pea samples excluded; n = 2 for pea and n = 4 for other treatments); letters denote significant differences (ANOVA, Tukey’s HSD, p < 0.05). (**C)** Euler diagram of ASVs detected in exudate-enriched communities and the initial soil inoculum; ASVs significantly enriched (orange) or depleted (grey) relative to the soil inoculum (DESeq2; adjusted p < 0.05, |log₂ fold change| > 2). (**D)** Volcano plot of all treatment vs the soil inoculum (significant ASVs colored by phylum, non-significant ASVs in grey; dashed lines mark the significance thresholds), and phylum composition of depleted and enriched ASVs. (**E)** Enriched ASVs unique to one exudate or shared by all four; bars give the number of enriched ASVs per category, colored by phylum; colored dots mark the treatment(s) defining each category; side bars give each treatment’s total number of enriched ASVs. (**F)** Relative abundance of enriched ASVs unique to one single-species enrichment or shared by all four, chosen to span the category’s phyla; ASVs are grouped by Phylum, with Proteobacteria split into Alpha- and Gammaproteobacteria; error bars, ± SE; points, individual replicates (n = 4 per treatment; 16 for shared ASVs).

Across the exudate enrichments, 972 ASVs were reproducibly detected, of which 365 (38%) were exclusive to exudate treatments and not detected in the initial soil inoculum, while 607 were shared (Fig. 6C, Table S8). Differential-abundance analysis relative to the initial inoculum identified 123 ASVs enriched in wheat, 106 in mustard, 90 in the mixture, 77 in sorghum, 35 in pea, while an average of 1,022 ASVs were depleted across exudate treatments compared to the soil inoculum (adjusted p < 0.05, |log_2_FC| > 2). Actinobacteriota accounted for 41% of depleted ASVs, followed by Planctomycetota (13%), Chloroflexi (10%), and Acidobacteriota (9%), whereas 62% of enriched ASVs belonged to Proteobacteria, split between Alphaproteobacteria (32%) and Gammaproteobacteria (30%), followed by Actinobacteriota (9%), Bacteroidota (8%), and Verrucomicrobiota (6%) (Fig. 6D).

Of the 25 distinct ASVs that ranked among the ten most abundant enriched ASVs of at least one treatment, 16 were Gammaproteobacteria (Fig. S4): Oxalobacteraceae (8, including 4 *Massilia*), Comamonadaceae (4, including *Variovorax*), *Pseudomonas* (3), and *Legionella* (1). Other abundant enriched ASVs belonged to Actinobacteriota, Firmicutes, Alphaproteobacteria and Bacteroidota. Twelve of the top-ranked ASVs were enriched in at least four of the five treatments: Oxalobacteraceae (4, including *Massilia*), Micrococcaceae (2, including *Paenarthrobacter*), Paenibacillaceae (2), *Pseudomonas* (2), Comamonadaceae (1), and *Ensifer* (1). Among the four single-species exudates, wheat and mustard selected the most distinctive communities, with 59 and 46 uniquely enriched ASVs, respectively, compared with 23 for sorghum and 8 for pea (Fig. 6E). Alphaproteobacteria were the largest group of uniquely enriched ASVs in wheat, mustard, and sorghum (30-37%) and were tied with Gammaproteobacteria in pea (2 ASVs each). After Proteobacteria, the phyla accounting for the largest proportions of uniquely enriched ASVs were Verrucomicrobiota in wheat, Firmicutes in mustard, and Bacteroidota in sorghum and pea. Representative uniquely enriched ASVs show taxonomic diversity of bacteria selectively enriched by each exudate mixture (Fig. 6F; Table S9). Wheat exudates selectively enriched ASVs affiliated with *Rhizobium*, *Noviherbaspirillum*, Pedosphaeraceae, *Mucilaginibacter*, and *Paenibacillus*. Mustard exudates recruited ASVs affiliated with *Sphingobium*, *Pseudomonas*, Bacilli, Sphingobacteriales, and *Microbacterium*. Sorghum exudates enriched ASVs from Rhizobiaceae, Comamonadaceae, *Flavobacterium*, *Pedococcus*-*Phycicoccus*, and *Fimbriiglobus*. Pea recruited *Pseudomonas*, *Novosphingobium*, *Caulobacter*, *Flavobacterium*, Gemmatimonadaceae, and Opitutaceae. Nine ASVs were enriched in all four single-species exudates, six of them Gammaproteobacteria: four Oxalobacteraceae (including *Massilia* and *Pseudoduganella*) and two Comamonadaceae. The remaining three were *Paenarthrobacter*, *Opitutus*, and *Reyranella* (Fig. 6E, F; Table S9). Together, these results indicate that sterile exudates from different plant species select for distinct microbial communities from the same soil inoculum while also recruiting a shared core of exudate-responsive ASVs, predominantly Gammaproteobacteria.

## Discussion

Plants differ widely in the chemistry they release belowground, and these differences are thought to contribute to host-specific microbial assembly and rhizosphere processes (Lebeis et al. 2015; Zhalnina et al. 2018; Hu et al. 2018; Fitzpatrick et al. 2018, 2020; McLaughlin et al. 2023; O’Banion et al. 2023). Yet it remains difficult to resolve how exudate chemodiversity is organized across plant functional groups, what ecological functions this chemical variation may encode, and whether contrasting exudate mixtures are sufficient to select distinct microorganisms from a shared soil community. Here, we used comparative metabolomics across eight cover crop species to define a quantitatively conserved exudate core and resolve functional-group specialization in exudate chemistry. We integrated this chemical framework with literature-supported functional annotation and microbial enrichments to investigate its implications for rhizosphere functions and microbial community assembly. The results reveal a stable primary-metabolite foundation overlaid by functional-group-specialized chemistry and connect this organization to distinct microbial assemblages.

### Root exudate chemodiversity separates core and specialized ecological strategies

Previous studies have demonstrated substantial variation in root exudation among cover crop species, cultivars, functional groups, and growth environments (Heuermann et al. 2023; Seitz et al. 2023). Our results extend this work by showing that this variation is organized within a chemical space structured into two complementary components: a quantitatively stable core metabolome dominated by primary metabolites and functional-group-specialized metabolomes enriched in secondary chemistry. The core region was dominated by amino acids and peptides, carbohydrates, and fatty acids, whereas the most differentiated regions contained shikimates and phenylpropanoids, alkaloids, terpenoids, and polyketides (Fig. 3). This organization indicates that patterns of conservation and specialization across plant groups align with the structural and biosynthetic relationships among metabolites. This suggests that differences among cover crops do not simply reflect random variation in the abundance of individual metabolites, but may represent distinct ecological strategies built upon a shared chemical foundation.

McLaughlin et al. defined a core exudate metabolome based on the shared occurrence of metabolites across plant species (McLaughlin et al. 2023). By additionally requiring statistical equivalence within a defined fold-change range, we identified metabolites that were not only shared but also exuded at relatively stable levels across functional groups (Fig. 4). This quantitative definition distinguishes a conserved chemical baseline from metabolites that are widespread but vary greatly in abundance. By analogy to compositional core microbiomes (Shade and Handelsman 2012), this combination of shared occurrence and quantitative consistency suggests common ecological roles across hosts. Because primary metabolites can serve as growth substrates, chemoattractants, and signaling molecules, their consistent exudation suggests that distinct cover crops may rely on the same compounds to feed, attract, and signal to rhizosphere microbes, potentially favoring conserved microbial functions.

Structure-level identifications show that, although legumes and brassicas draw most of their specialized metabolites from the shikimates and phenylpropanoids pathway, their exudates contain clearly differentiated metabolite repertoires, suggesting distinct belowground chemical strategies (Fig. 4). Legume exudates showed extensive phenolic diversity, including chalcones and isoflavones, together with a distinct set of triterpenoid glycosides such as soyasaponins I and Be. Brassica exudates were instead characterized by diverse coumarins, along with indole-3-carboxaldehyde derivatives, syringaldehyde, and the glucosinolate breakdown product goitrin. In both plant groups, structural diversification centered on related isoflavones in legume exudates (daidzein, formononetin, calycosin, and biochanin A) and related coumarins in brassica exudates (esculetin, scopoletin, fraxetin, and isofraxidin). Although these metabolites are closely related, a single substitution in their structures can substantially alter chemical reactivity and biological activity. Scopoletin selectively inhibits soil-borne fungal pathogens while sparing beneficial pseudomonads (Stringlis et al. 2018), whereas the catechol groups in the closely related coumarin fraxetin and esculetin enable the efficient mobilization of Fe from Fe(III) oxides (Sisó-Terraza et al. 2016). Likewise, among the flavonoids in legume exudates, 7,4′-dihydroxyflavone induces *nod* genes in the clover-rhizobium symbiosis, whereas formononetin represses them (Djordjevic et al. 1987). Diversifying related metabolites, rather than evolving new biosynthetic pathways, may therefore allow plant functional groups to specialize chemically at limited metabolic cost while retaining functional breadth (Liu et al. 2006). Together, these results support a model in which cover crop functional groups deploy distinct specialized metabolites on a shared primary-metabolite background, with structural diversification within each group providing a plausible basis for complementary rhizosphere functions.

### Core and specialized metabolomes encode complementary rhizosphere functions

Inferring ecological function from untargeted metabolomics data remains a central challenge in rhizosphere chemical ecology (Finkel et al. 2020; Genesiska et al. 2025). Thousands of detected features can now be organized by structural similarity and annotated at multiple levels of chemical taxonomy (Dührkop et al. 2020; M. Wang et al. 2016), but no established approach systematically translates these annotations into evidence-supported rhizosphere functions at metabolome scale. To address this gap, we used RhizoFunc (Frémont and Zhalnina 2026), which links exudate compounds to primary and secondary rhizosphere functions within a defined functional taxonomy. Because only 84 of the 773 core and specialized metabolites (11%) could be linked to literature-supported functions with high or medium confidence, the functional profiles discussed below reflect the best-characterized fraction of the exudate metabolome and should be viewed as hypothesis-generating predictions requiring experimental validation.

The assignments spanned 17 distinct rhizosphere functions, unevenly distributed across the core and specialized metabolomes, pointing to complementary roles for these fractions (Fig. 5). The core metabolome showed the greatest functional breadth, with assignments dominated by growth substrate-driven community selection, followed by allelopathy and chemotaxis-based microbial attraction. Together, the substrate- and chemotaxis-associated functions suggest that the core metabolome provides a shared recruitment environment in which widely exuded compounds support microbial growth or guide microorganisms toward the root. The presence of allelopathic compounds in the core fraction further suggests a shared allelopathic potential among cover crops that could mediate plant-plant interactions. Taken together, these assignments suggest that the core metabolome is not merely a nonspecific chemical background, but that consistently exuded compounds may contribute to several fundamental rhizosphere processes, including microbial recruitment, nutrient acquisition, and plant-plant interactions.

The specialized metabolomes contributed a narrower but more differentiated set of predicted functions. Functions assigned to legume-specialized metabolites were dominated by symbiotic recognition and recruitment, pathogen inhibition, and allelopathy, consistent with the established roles of isoflavonoids and related phenylpropanoids in rhizosphere signaling and defense (Hassan and Mathesius 2012). Brassica-specialized metabolites spanned micronutrient mobilization, pathogen inhibition, allelopathy, and chemotaxis. Among these, coumarins were assigned to both pathogen inhibition and micronutrient mobilization, reflecting their established roles as antimicrobial compounds, such as scopoletin, and as Fe-complexing metabolites that support plant nutrition, such as esculetin (Fig. 5B). In contrast, grass-specialized metabolites received few high- or medium-confidence assignments, mostly to growth substrate-driven community selection, which limits comparison with the other plant groups.

Together, the chemical and functional classifications support a hierarchical model of rhizosphere assembly. In this model, core metabolites establish a broadly accessible resource and signaling environment, which specialized metabolites then modify by recruiting or inhibiting microorganisms according to their ability to recognize, metabolize, tolerate, or detoxify group-specific compounds. We therefore asked whether contrasting exudate mixtures alone are sufficient to select distinct microbial communities from a shared soil inoculum.

### Root exudates select distinct microbial assemblages from a shared soil inoculum

Natural rhizospheres integrate plant-derived chemical inputs with root architecture, spatial gradients, microbial transformations, and reciprocal plant-microbe feedbacks, making it difficult to isolate the direct contribution of exudate chemistry to community assembly (Zhalnina et al. 2018; Philippot et al. 2013; Kuzyakov and Blagodatskaya 2015; Baker et al. 2024). By exposing a shared agricultural-soil inoculum to sterile exudates from pea, mustard, wheat, and sorghum, we isolated the selective potential of contrasting exudate mixtures. The resulting microbial communities differed significantly among all four plant treatments (Fig. 6A), demonstrating that exudate composition alone was sufficient to generate reproducible differences in microbial assembly under enrichment conditions.

This design complements previous cover crop field and soil microcosm studies that connected exudate variation to time-resolved microbial taxonomic and functional responses (Cazzaniga et al. 2023; Seitz et al. 2024; Maciá-Vicente et al. 2024). Whereas those systems retain more of the complexity of soil processes, our serial enrichments provide a controlled test of whether native exudate mixtures can directly select different taxa from the same microbial pool.

Exudate exposure preferentially enriched ASVs affiliated with Proteobacteria, Actinobacteriota, and Bacteroidota, while depleting many ASVs belonging to Actinobacteriota, Planctomycetota, Chloroflexi, and Acidobacteriota (Fig. 6D). This broad taxonomic shift resembles patterns frequently observed across the bulk-soil-to-rhizosphere transition (Bulgarelli et al. 2015; Shi et al. 2015; Lu et al. 2006; Peiffer et al. 2013; Chaparro et al. 2014), suggesting that exudate-driven community restructuring is partly conserved across plant species and soil types. Nevertheless, the magnitude of this response was probably amplified by the simplified culture conditions, and depletion does not imply that these lineages are excluded from intact rhizospheres, where mineral surfaces, spatial structure, polymeric carbon, and cross-feeding create additional niches. In addition, a substantial fraction of reproducibly detected ASVs occurred in the exudate treatments but was not detected in the initial soil samples. These organisms were likely present at abundances below the sequencing detection limit and subsequently increased during enrichment. Their response is nevertheless consistent with exudate-mediated recruitment from the rare soil microbial seedbank (Dawson et al. 2017). The ability of low-abundance populations to proliferate in response to particular exudate mixtures may therefore be an important source of plant-specific community assembly in soils.

Exudate-driven assembly resolved both shared and host-specific responses (Fig. 6E-F). Gammaproteobacteria predominated among the abundant ASVs enriched across multiple treatments (Fig. S4) and accounted for six of the nine ASVs enriched in all four single-species treatments. Core metabolites consistently present across exudates may contribute to this common response. For instance, core amino acids and choline are established chemoattractants for characterized strains of *Pseudomonas* and *Ensifer*, respectively (Oku et al. 2012; Webb et al. 2017). The ability of these broadly responsive taxa to tolerate or exploit specialized chemistry may also contribute to their success across exudate enrichments. Coumarin catabolism, for example, supports root colonization by certain *Pseudomonas* strains under iron deficiency (Gu et al. 2026), and *Variovorax* (Comamonadaceae) is favored on the roots of coumarin-exuding *Arabidopsis* (Stringlis et al. 2018). Together, these observations suggest that key Gammaproteobacteria are enriched not only by core metabolites but also by their capacity to tolerate a wide range of specialized metabolites.

Beyond this shared response, each single-species exudate enriched a unique subset of ASVs, suggesting an additional layer of microbial selection associated with plant-specific chemistry (Fig. 6E-F). These ASVs spanned lineages with documented plant associations, including *Paenibacillus* (wheat), *Sphingobium* (mustard), Comamonadaceae (sorghum), and *Novosphingobium* (pea). Members of these taxa have been reported to colonize roots, induce disease resistance, degrade specialized metabolites, regulate root growth, or fix nitrogen and promote growth in other plant hosts (Samain et al. 2019; Nakayasu et al. 2023; Qi et al. 2022; Rangjaroen et al. 2017). The pea-enriched *Novosphingobium* and *Caulobacter* (Fig. 6F; Table S9), for example, mirror the reported enrichment of *Novosphingobium* and Caulobacteraceae in the soybean rhizosphere and following soyasaponin Bb amendment (Fujimatsu et al. 2020). Similarly, the mustard-enriched *Sphingobium* may be linked to *Brassica*-specialized syringaldehyde, which supports the growth of a *Sphingobium* strain *in vitro* (Kamimura et al. 2017). Overall, these patterns are consistent with the proposed two-component model: broadly enriched genera include bacteria that respond to core metabolites and are capable of metabolizing specialized compounds, while species-specific ASVs align with lineages responsive to characteristic specialized metabolites, such as legume-exuded saponins.

Collectively, these findings connect the organization of cover crop exudate chemodiversity to its capacity to select microbial communities, supporting a model of rhizosphere assembly in which widely available core metabolites recruit a shared set of exudate-responsive bacteria, while quantitative and compositional differences in specialized chemistry drive host-specific selection. By combining comparative metabolomics, functional annotation, and experimental community selection, our work establishes a mechanistic framework for testing how exudate composition shapes microbial assembly, with direct implications for the rational design of microbial inoculants and the targeted deployment of cover crops to maximize rhizosphere-mediated ecosystem services.

## Acknowledgements

This study was financially supported by the Energy & Biosciences Institute (EBI) through the EBI-Shell program (AWD6357). LC-MS/MS metabolomics analyses were performed at the Analytical & Biological Mass Spectrometry Core Facility, supported by the Office of Research and Partnerships at the University of Arizona. Generative AI tools, including ChatGPT (OpenAI), Claude and Claude Code (Anthropic), were used during this study to assist with literature review, code development for data processing and analysis, and editing of the manuscript text. All AI-assisted outputs were reviewed and verified by the authors.

## Author contributions

AF, EW and KZ conceived and designed the study. AF, EW and KZ performed the experiments, and LW acquired the metabolomics data. AF analyzed and interpreted the data with contributions from VE, NT, JC and KZ. AF and KZ wrote the manuscript with contributions from VE, EW, NT, LW and JC. All authors read and approved the final manuscript.

## Figures

- Fig. S1 LC-MS/MS data quality, feature processing and annotation summary
- Fig. S2 Shannon diversity of root exudate profiles of each cover crop species on days 15 and 25
- Fig. S3 Divergence of exudate-enriched microbial communities from the initial soil inoculum
- Fig. S4 Most abundant enriched amplicon sequence variants in each exudate enrichment

## Methods

- Methods S1 Seed surface sterilization and germination
- Methods S2 Hydroponic culture system, vessel preparation and sterility monitoring
- Methods S3 Exudate extraction and LC-MS/MS sample preparation
- Methods S4 LC-MS/MS chromatographic and mass spectrometric parameters
- Methods S5 Untargeted feature detection, alignment and filtering parameters
- Methods S6 Metabolite annotation acceptance thresholds, integration and curation
- Methods S7 Metabolomics statistical analyses
- Methods S8 RhizoFunc functional annotation pipeline
- Methods S9 Enrichment culture preparation and controls
- Methods S10 Amplicon library preparation and sequence processing parameters
- Methods S11 Identification of medium-responsive contaminant amplicon sequence variants

## Tables

- Table S1 Total organic carbon and total nitrogen of the exudate solutions collected for metabolomics and for microbial enrichment
- Table S2 Metabolite annotations, confidence levels and supporting evidence for all retained features
- Table S3 RhizoFunc functional taxonomy of seven rhizosphere functional domains and 36 functional families
- Table S4 RhizoFunc functional assignments, confidence ratings, justifications and supporting references for core and specialized metabolites
- Table S5 PERMANOVA of exudate metabolomes by plant functional group and by species
- Table S6 Core and functional-group-specialized metabolites with high-confidence annotations
- Table S7 PERMANOVA and multivariate dispersion tests among exudate enrichment treatments
- Table S8 Taxonomy, detection and differential abundance of all retained amplicon sequence variants
- Table S9 ASVs uniquely enriched by one exudate or enriched by all four single-species exudates

