## Supplementary material for "Core and specialized root exudates define chemical niches for microbiome assembly across plant functional groups": Figures S1-S4

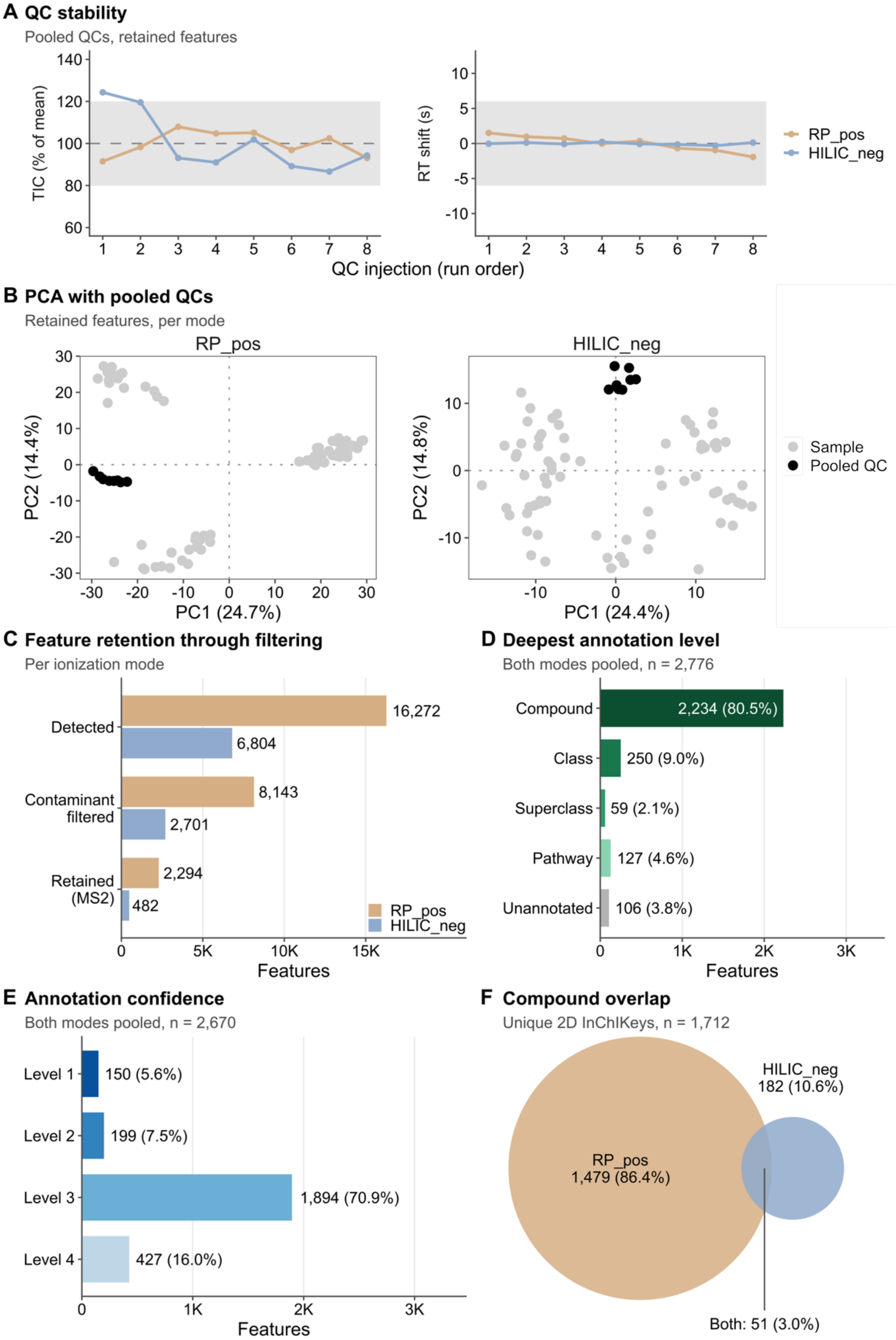


**Figure S1** LC-MS/MS data quality, feature processing and annotation summary. **A** Stability of the pooled quality-control (QC) samples injected throughout each run (n = 8 per mode), in injection order: summed peak area of the retained features as a percentage of the series mean (left), and median retention-time shift of the retained features from their mean across QC injections (right). Grey bands mark the acceptance limits (summed area within ±20% of the mean; retention-time shift within ±6 s). **B** Principal component analysis of biological samples (grey; n = 74 per mode) and pooled QC samples (black), per ionization mode, on log2(area + 1)-transformed, centred and scaled peak areas of the retained features detected in at least half of the injections (RP-pos, n = 1,852; HILIC-neg, n = 405). **C** Feature retention through quality control in the RP-pos and HILIC-neg datasets: features detected, remaining after contaminant filtering, and retained for statistics and annotation (features with an MS/MS spectrum). **D** Deepest NPClassifier (NPC) chemical-ontology level (Kim et al. 2021) reached by annotation (compound, class, superclass, or pathway) among retained features of both modes pooled (n = 2,776). **E** Distribution of annotation confidence levels (1 = confirmed with standards) among annotated features of both modes pooled (n = 2,670). **F** Euler diagram of compound-level annotations shared between the RP-pos and HILIC-neg datasets, compared by unique 2D InChIKey. In B and C, counts are per feature, so a compound detected in both modes is counted twice.

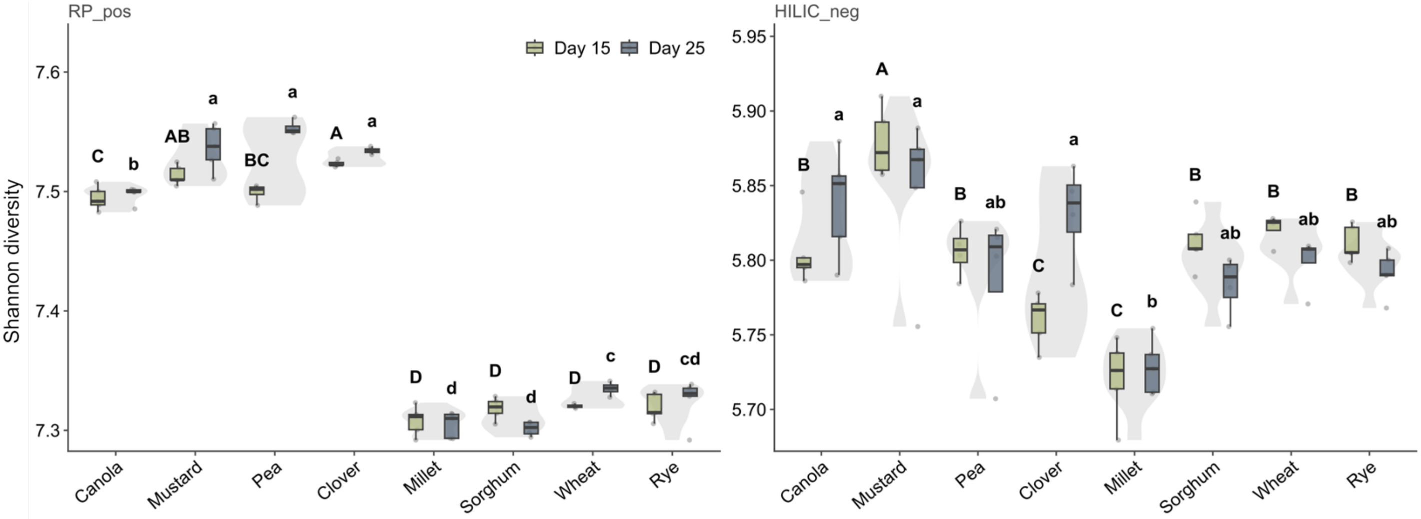


**Figure S2** Exudate Shannon diversity of each species’ exudates on day 15 and day 25, RP-pos and HILIC-neg; n = 4-5 vessels per species and day. Uppercase (day 15) and lowercase (day 25) letters denote significant differences among species within each day (one-way ANOVA with Tukey’s HSD, $p < 0.05$. Boxes span the interquartile range (IQR) with the median as center line; whiskers extend to 1.5 × IQR; points are individual vessels and grey violins show their distribution.

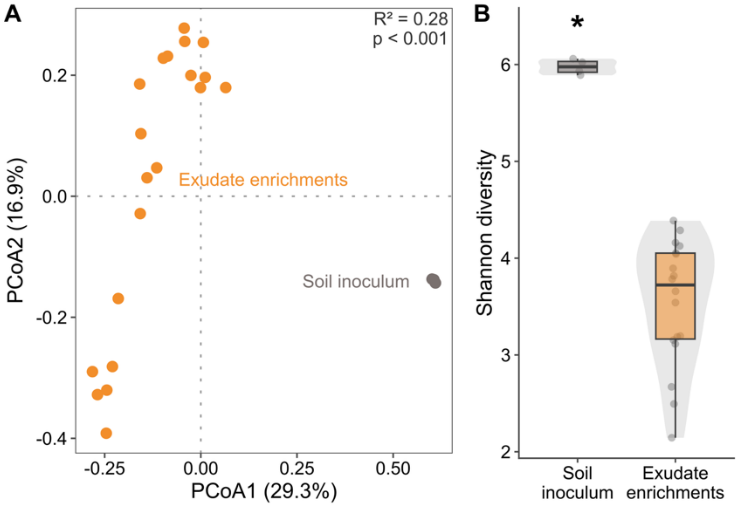


**Figure S3** Exudate-enriched microbial communities diverge from the initial soil inoculum. **A** Principal coordinates analysis (PCoA) of Bray-Curtis dissimilarities between communities grown on root exudates ($n = 20$) and the soil inoculum ($n = 4$); $R^2$ and $p$ from PERMANOVA. **B** Shannon diversity of the same two groups (rarefied data; two low-depth pea samples excluded, $n = 18$ and $n = 4$); asterisk, Welch’s two-sample t-test, $p < 0.001$.

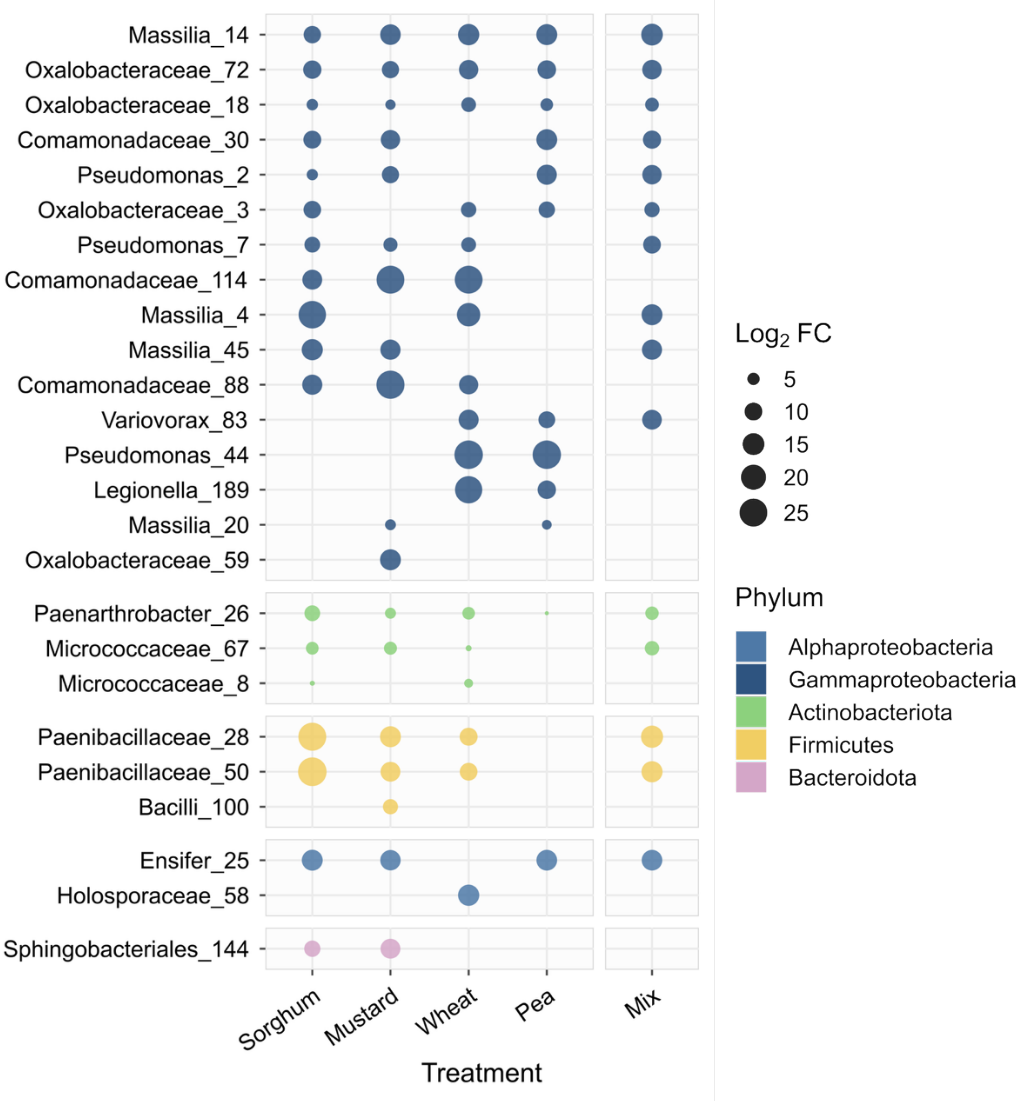


**Figure S4** Exudate enrichment composition. The ten most abundant enriched ASVs per treatment (DESeq2 against the soil inoculum, adjusted $p < 0.05$, $|log_2$ fold change$| > 2$), grouped by phylum, with Proteobacteria split into Alpha- and Gammaproteobacteria; dot size shows the $log_2$ fold change relative to the soil inoculum.
