## Supplementary material for "Core and specialized root exudates define chemical niches for microbiome assembly across plant functional groups": Methods S1-S11

### Supplementary Materials and Methods

#### S1. Seed surface sterilization and germination

Seeds were surface-sterilized in a biosafety cabinet using species-specific procedures adapted from published protocols (Bordallo et al. 2002; Mouradov et al. 2006; Niu et al. 2018). Mustard and millet seeds were treated with 5% sodium hypochlorite for 5 min and 1% sodium hypochlorite for 20 min, respectively. Canola seeds were immersed in 70% ethanol for 1 min and then treated with 6% sodium hypochlorite for 10 min. Pea seeds were immersed in 70% ethanol for 3 min and agitated for 35 min in sterile sodium hypochlorite solution containing 2% Tween. Clover seeds were immersed in 70% ethanol for 3 min, rinsed, and agitated in 10% sodium hypochlorite for 15 min. Wheat, cereal rye, and sorghum seeds were soaked overnight in sterile ultrapure water, heat-treated in a water bath for 7.5 min at 47 °C (wheat and rye) or 49 °C (sorghum), and sonicated for 2.5 min; these seeds were subsequently immersed in 70% ethanol for 2 min and treated with 6% sodium hypochlorite for 4 min (wheat and rye) or 5 min (sorghum). Following the final treatment, all seeds were rinsed three times with sterile ultrapure water.

Seeds were germinated on 0.8% (w/v) agar containing one-tenth-strength Murashige and Skoog (MS) medium adjusted to pH 5.5 and maintained at 24 °C under a 12-h light/12-h dark photoperiod. Seedlings were transferred to culture vessels after germination, generally after 4 days, with longer germination periods used for wheat and cereal rye. Surface-sterilization efficacy was independently assessed by incubating three randomly selected sterilized seeds and an aliquot of the final rinse water on LB and potato dextrose agar at 27 °C in darkness for 10 days.

#### S2. Hydroponic culture system, vessel preparation, and sterility monitoring

Glass beads used as the inert growth substrate were thoroughly washed, air-dried, baked at 400 °C for 4 h, and autoclaved before use. Microbox bases and lids (SACO2, Belgium) were rinsed with ultrapure water, dried, and autoclaved separately. All vessel preparation and seedling transfers were performed in a biosafety cabinet using sterilized forceps and other sterile materials. Each vessel received 2.1 kg of sterile glass beads, two seedlings, and 325 mL of sterile one-tenth-strength MS medium (pH 5.5), and was securely closed and sealed with gas-permeable tape before transfer to the growth chamber. Five days after seedling transfer, the medium was aseptically removed and replaced with 325 mL of sterile one-fifth-strength MS medium (pH 5.5); after each subsequent exudate collection, the medium was replenished with fresh sterile one-fifth-strength MS medium.

Sterile conditions were maintained throughout the 35-day experiment: culture vessels remained sealed between manipulations, and every opening, medium exchange, and sample collection was conducted in a disinfected biosafety cabinet using sterile serological pipettes and collection vessels. At each sampling point, approximately 300 mL of exudate-containing medium was transferred into a sterile 500-mL vacuum-filtration unit and filtered through a 0.2-μm membrane. An aliquot of the remaining, unfiltered medium was plated on LB agar and incubated at 27 °C in darkness for 10 days to monitor bacterial contamination. Plant-free Microbox vessels were maintained and processed alongside planted vessels to monitor contamination originating from the medium, substrate, or collection procedure.

#### S3. Exudate extraction and LC-MS/MS sample preparation

The 280-mL exudate fractions reserved for metabolomics were lyophilized to dryness and stored at -80 °C until extraction. Each dried residue was resuspended in 7 mL of LC-MS-grade methanol, vortexed for 30 s, and sonicated on ice for 20 min. Samples were centrifuged at 7,000 × g for 3 min at 4 °C to precipitate salts, and 6 mL of supernatant was transferred to a clean tube without disturbing the pellet. The supernatant was incubated at -20 °C for 1 h for further salt precipitation and centrifuged again at 7,000 × g for 3 min at 4 °C. Five milliliters of supernatant was transferred to a clean tube and centrifuged at 10,000 × g for 3 min. The resulting supernatant was divided into two 2.5-mL aliquots for reversed-phase positive-mode (RP-pos) and hydrophilic-interaction chromatography negative-mode (HILIC-neg) analyses. Aliquots were evaporated to dryness in a vacuum concentrator at 35 °C for 3 h and stored at -80 °C until analysis. Extraction blanks were processed in parallel using the same procedure.

Immediately before LC-MS/MS analysis, dried RP-pos and HILIC-neg extracts were separately resuspended in 300 µL of the corresponding mode-compatible solvent, vortexed for 30 s, sonicated on wet ice for 20 min, and centrifuged at 7,000 × g for 3 min at 4 °C. Supernatants were passed through 0.2-µm Nanosep Bio-Inert centrifugal filter devices (Pall Corporation) and transferred into LC-MS vials.

#### S4. LC-MS/MS chromatographic and mass spectrometric parameters

For RP-pos, 1 µL of each extract was injected onto an ACQUITY Premier HSS T3 column (1.8 µm, 2.1 × 150 mm; Waters Corporation) maintained at 45 °C with a flow rate of 300 µL $min^{-1}$. Mobile phases A and B consisted of water and methanol, respectively, each containing 0.1% (v/v) formic acid. The gradient was held at 1% B from 0 to 3 min, increased linearly to 95% B from 3 to 19 min, and held at 95% B from 19 to 20 min. For HILIC-neg, 1 µL of each extract was injected onto an ACQUITY UPLC BEH Amide column (1.7 µm, 2.1 × 150 mm; Waters Corporation) operated at the same temperature and flow rate. Mobile phase A consisted of acetonitrile and water (90:10, v/v) containing 10 mM ammonium acetate and 0.1% formic acid; mobile phase B consisted of 50% (v/v) acetonitrile in water containing 10 mM ammonium acetate and 0.1% formic acid. The same gradient timing was used for both chromatographic methods.

Mass spectra were acquired using higher-energy collisional dissociation. Source parameters were: spray voltage, 3.5 kV (positive mode) and 2.5 kV (negative mode); capillary temperature, 350 °C; auxiliary-gas heater temperature, 350 °C; and S-lens radiofrequency level, 50 arbitrary units. Full-scan spectra were acquired over m/z 65-975 at a resolving power of 120,000 (full width at half maximum at m/z 200), with a normalized automatic gain control (AGC) target of 50% and a maximum injection time of 100 ms. Data-dependent MS/MS spectra were acquired at a resolving power of 30,000, with a normalized AGC target of 50%, automatic maximum injection time, an isolation width of 1.2 m/z, and stepped normalized collision energies of 20%, 40%, and 80%.

#### S5. Untargeted feature detection, alignment, and filtering parameters

RP-pos and HILIC-neg data were processed separately in MZmine 3.9.0 (Schmid et al. 2023). MS1 noise thresholds were $5 \times 10^5$ (RP-pos) and $1 \times 10^5$ (HILIC-neg); the MS/MS noise threshold was 10 for both modes. Chromatograms were constructed with the ADAP algorithm, requiring at least four consecutive scans, and deconvolved using the local-minimum resolver. Isotopologues were grouped, and features were aligned across samples using a mass tolerance of 5 ppm and retention-time tolerances of 0.15 min (RP-pos) and 0.10 min (HILIC-neg). Aligned features were retained when detected in at least 12 samples or when associated with an MS/MS spectrum. Missing peaks were gap-filled, duplicate rows were consolidated, and co-eluting features with correlated peak shapes were grouped using metaCorrelate. Ion-identity networking (Schmid et al. 2021) was applied using mode-specific adduct, neutral-loss, multimer, and complex libraries to assist the identification of redundant adducts and in-source fragments. Peak-area tables were exported for statistical analysis, and consensus MS/MS spectra were exported for SIRIUS and GNPS Feature-Based Molecular Networking (FBMN).

Subsequent filtering was performed per ionization mode in R v4.5.0. Features were required to occur in at least three biological replicates of one species-by-time-point condition. Features detected in more than one blank sample were tested against each blank type separately (no-plant collection controls and solvent extraction blanks) using limma on log2-transformed peak areas (pseudocount = smallest non-zero area), with one group per experimental condition (species × sampling day) and per blank type. A condition was considered above background when it exceeded every blank type with a adjusted $P < 0.05$ in both the moderated t-test and a TREAT test against a fold-change threshold of 3. Features were retained only if at least two conditions were above background; the rest were excluded as contaminants. Features detected in at most one blank were retained without testing. Downstream analyses were restricted to features with an associated MS/MS spectrum or membership in an ion-identity group containing an MS/MS-bearing feature.

#### S6. Metabolite annotation acceptance thresholds, integration, and curation

For in silico predictions, the top-scoring CSI:FingerID structure was retained after excluding candidates in the lowest decile of the confidence-score distribution, and CANOPUS NPClassifier assignments were accepted at probabilities $\geq 0.60$. Matching against the in-house library of 1,263 authentic standards required mass and retention-time errors $\leq 5$ ppm and $\leq 0.25$ min, respectively; complete matches additionally required MS/MS agreement and a retention-time error $\leq 0.08$ min.

Annotation outputs were standardized and integrated to identify the most strongly supported candidate for each feature. Chemical identifiers and structures were harmonized against PubChem, and structures with valid SMILES were classified using NPClassifier (Kim et al. 2021). Conflicting annotations were resolved using a fixed ranking scheme that considered authentic-standard evidence, agreement among independent MS/MS tools, mass accuracy, compatibility with ion-identity adduct assignments, and chemical-class agreement within molecular-network communities. Redundant adducts, isotopologues, in-source fragments, and duplicate annotations sharing a two-dimensional InChIKey within a 0.5-min retention-time window were collapsed to compound-level entries; unannotated features were not merged, and the most abundant feature within each compound group was retained as its representative ion.

#### S7. Metabolomics statistical details

Gap-filled feature intensities were log2-transformed after adding a pseudocount equal to the smallest non-zero value in the dataset. Non-metric multidimensional scaling used up to 100 random starts. UMAP was applied to the precomputed DreaMS distance matrix of all QC-passing features. For DreaMS-based molecular networks, edges with cosine similarity $< 0.60$ were removed, communities were detected using the Louvain algorithm with a fixed random seed of 123, intercommunity edges were then removed, and communities were simplified using maximum-weight spanning trees and a $t = 5$ spanner-based procedure (Coler et al. 2026).

For visualization of specialized metabolites, features with annotation confidence levels 1-2 or GNPS spectral-library matches were converted to within-feature z-scores across samples. Before scaling, zero intensities were replaced with one-hundredth of the smallest non-zero intensity, and redundant co-eluting features assigned to the same compound were collapsed by averaging their sample-level z-scores.

#### S8. RhizoFunc functional annotation pipeline

Functional assignments were obtained from RhizoFunc v1.0-beta (Frémont and Zhalnina 2026) which maps compounds onto a curated, hierarchical taxonomy of rhizosphere-relevant functional domains and families (Table S3). RhizoFunc draws on topic-guided searches of public bibliographic databases. For each compound, the literature was searched using its annotated name and synonyms. Retrieved records were screened for relevance to root exudates, the rhizosphere or broader plant, soil and microbial contexts. The most relevant records were ranked and condensed into compound-specific evidence statements with the help of a large language model (LLM; Gemini 2.5 Flash-Lite). When no direct evidence was found, the curated corpus was searched for related or analogous compounds.

Each compound was then classified by an LLM under deterministic settings (Claude Sonnet 5). The model's inputs were the compound's chemical annotation (molecular formula and chemical classification), the retrieved literature evidence and the functional taxonomy. Structured outputs recorded the assigned functional family or families, the type of supporting evidence (direct, analogous or inferential), a justification and a confidence rating (High, Medium or Low). Rule-based post-processing set a ceiling on confidence, so assignments without direct literature support could not receive the highest rating.

#### S9. Enrichment culture preparation and controls

Each treatment was established in four replicate cultures by combining 4.0 mL of exudate from paired plant replicates with 0.8 mL of soil slurry in 10-mL sterile capped test tubes. Cultures were incubated for 5-7 days at 27 °C in darkness. Following the first incubation (generation G1), 0.8

mL of each culture was transferred into 4.0 mL of fresh, treatment-matched substrate; this procedure was repeated twice to generate G2 and G3 communities, yielding three enrichment generations over approximately three weeks. All culture preparation and transfers were performed aseptically.

A baseline inoculum control (T0) was prepared in quadruplicate by combining 4.0 mL of the four-species exudate mixture with 0.8 mL of soil slurry, vortexing, and sampling immediately without incubation. No-exudate controls received 4.0 mL of plant-free medium collected from identically maintained unplanted vessels and 0.8 mL of live soil slurry. No-inoculum controls received 4.0 mL of the four-species exudate mixture and 0.8 mL of soil slurry sterilized by passage through a 0.2-µm syringe filter (Acrodisc 32-mm Supor membrane). Controls were propagated using the same transfer schedule as the exudate treatments. Aliquots of the G3 cultures (T1) were collected for 16S rRNA gene amplicon sequencing alongside the T0 inoculum and control samples.

#### S10. Amplicon library preparation and sequence processing parameters

Enrichment cultures were pelleted at 10,000 × g for 7 min before DNA extraction with the PowerSoil Pro Kit (Qiagen). The V4 region of the prokaryotic 16S rRNA gene was amplified using primers 515F (5′-GTGCCAGCMGCCGCGGTAA-3′) and 806R (5′-GGACTACHVGGGTWTCTAAT-3′). Amplicons were gel-purified, end-repaired, A-tailed, ligated to Illumina adapters, PCR-amplified, size-selected, and purified by Novogene. Library size and concentration were assessed by automated electrophoresis and quantitative PCR, respectively, before pooled paired-end sequencing on an Illumina NovaSeq 6000 instrument.

Demultiplexed paired-end reads, with barcode, primer, and adapter sequences removed, were processed in QIIME 2 amplicon-2025.4 (Bolyen et al. 2019). Amplicon sequence variants (ASVs) were inferred with DADA2 (Callahan et al. 2016), truncating forward and reverse reads at 182 and 177 nucleotides, respectively; paired reads were merged, chimeras were removed using the consensus method, and other parameters were retained at their defaults. Taxonomy was assigned using the QIIME 2 classify-sklearn naive Bayes classifier (Bokulich et al. 2018) trained on the SILVA 138 reference database clustered at 99% sequence identity (Quast et al. 2013). ASVs classified as Eukaryota, mitochondria, or chloroplasts and sequences unassigned at the domain level were removed. The feature table, taxonomy, representative sequences, and phylogenetic tree were imported into R v4.5.0 and integrated as phyloseq objects (McMurdie and Holmes 2013). Occurrence filtering retained ASVs detected in at least two replicate samples of at least one treatment. For alpha-diversity analyses, samples were rarefied to 87,828 reads after inspection of rarefaction curves; this threshold excluded two low-depth pea samples. Non-rarefied counts were retained for differential-abundance and beta-diversity analyses.

#### S11. Identification of medium-responsive contaminant ASVs

Contaminant ASVs responding to medium composition independently of exudate addition were identified using the no-exudate control. Candidate contaminants were ASVs enriched relative to T0 in both the no-exudate control and at least one exudate treatment (DESeq2 Wald test, adjusted

$P < 0.05$ and log2 fold change $> 1$). Candidates were rescued when a factorial DESeq2 model showed significantly greater abundance in an exudate treatment than in the no-exudate control ($P < 0.05$), or when their prevalence was $\leq 25\%$ in the control but $\geq 75\%$ in an exudate treatment with a higher mean normalized abundance. This procedure identified and removed 81 ASVs, leaving 2,390 ASVs for downstream analyses.
